# Producing an ethanol-acetate mixture in the syngas-fermenting first stage reduces the pH-control requirements in the yeast-producing second stage of a CO-to-Protein system

**DOI:** 10.64898/2026.12.22.776063

**Authors:** Lisa Marie Schmitz, Joshua B. McCluskey, Saskia T. Baur, Alfred M. Spormann, Largus T. Angenent

## Abstract

C1 gases can be used as a carbon source for microbial protein production. Here, we integrated CO-based gas fermentation (Stage A) with microbial protein production using the yeast *Saccharomyces cerevisiae* (Stage B). Both ethanol and acetate are promising substrates for yeast, but a mixture of the two has not been explored extensively. We found that yeast utilized ethanol and acetate simultaneously. During continuous cultivation, the ethanol-acetate mixture increased the biomass yield 1.6-fold to 0.45 g g^−1^, from the previously reported 0.28 g g^−1^ with acetate as the sole carbon source. A maximum volumetric biomass production rate of 0.21 g L^−1^ h^−1^ was reached. In addition, co-utilization of ethanol and acetate stabilized the pH, requiring only minimal additions of acid or base for pH control, which is a 28-fold reduction in acid consumption compared to previous studies.

**Sustainability Statement:** This study primarily contributes to UN Sustainable Development Goal 12 (Responsible Consumption and Production) by investigating the conversion of carbon-containing gas streams, such as carbon monoxide, into microbial protein via a two-stage fermentation process. The combined use of ethanol and acetate increased yeast biomass yield by approximately 60% and substantially reduced pH-control reagent requirements compared with a previously reported acetate-only cultivation. These findings support the development of resource-efficient, land-independent protein production systems that are accessible to a wide range of people with reduced chemical inputs. The study has also relevance to SDG 2 (Zero Hunger) and SDG 13 (Climate Action).

## 1. Introduction

Microbial protein is a nutritious and versatile protein source that can be produced from recovered carbon streams, offering an alternative to animal-based protein production. Various substrates have been explored for microbial protein production, with C1 and C2 molecules being particularly attractive because they can be derived from waste gases and are independent of arable land. A two-stage bioprocess system was designed and successfully integrated to continuously cultivate the yeast *Saccharomyces cerevisiae* as a source of microbial protein using acetate as an intermediate for several weeks [1,2]. Acetate has the advantage of being a central metabolite in carbon metabolism and can, therefore, be utilized by a diverse range of heterotrophic microbes. However, as the salt of acetic acid, it requires extensive pH control during fermentation. In comparison, ethanol offers considerable advantages as a substrate due to its minimal impact on pH and its higher energy density relative to acetate [3]. In yeast metabolism, ethanol is first oxidized to acetaldehyde and then to acetate, generating two moles of reduced pyridine nucleotides (NADH and/or NADPH) per mole of ethanol consumed, and thereby providing additional reducing power for biomass formation [4,5]. A recent meta-analysis of more than 100 studies of ethanol-based microbial protein production from conventional, bio-based, and waste-derived sources demonstrated that ethanol is an efficient substrate enabling biomass concentrations of 14-230 g L^-1^ and volumetric biomass production rates of 11-13 g L^-1^ h^-1^ [6].

Similar to acetate, ethanol can be produced sustainably through gas fermentation of CO using a specific group of acetogenic bacteria such as the model microbe *Clostridium ljungdahlii. C. ljungdahlii* metabolizes CO alone, or with CO_2_ and H_2_, *via* the Wood-Ljungdahl pathway to mixtures of ethanol and acetate [7]. Efficient conversion of acetate to ethanol was particularly observed in the presence of a high concentration of CO, as CO oxidation generates large amounts of reduced ferredoxin (Fd_red_). Fd_red_, on the one hand, drives the reductive methyl branch of the WLP, and on the other hand provides electrons for the reduction of acetate to ethanol, which is catalyzed by a monofunctional aldehyde:ferredoxin oxidoreductase (AOR) [8]. Richter et al. [9] developed a thermodynamic model indicating that high intracellular concentrations of acetic acid enable the redirection of surplus reducing equivalents toward ethanol production. A two-phased process with an acetogenic bioreactor coupled to a solventogenic bioreactor at a lower pH was found to be most efficient for converting syngas into ethanol [10]. In a recent publication, Schulz et al. [11] investigated ethanol production from pure CO, simulating the second stage of the two-phased system described by Richter et al. [9] by continuously adding 15 mM acetate. Acetate augmentation resulted in an increase of over 240% in volumetric ethanol production rates [12,13]. In addition, a tunable mixture of ethanol and acetate can be produced in such a two-stage system.

Importantly, mixed streams of ethanol and acetate do not only result from syngas fermentation. The electrochemical CO_2_/CO reduction with copper catalysts also produces a mixture of ethanol and acetate, with an acetate-to-ethanol production ratio that depends on catalyst composition and the engineered cathode microenvironment (examples are listed in **Table S1** of the Supplementary Data) [14]. Thus, a yeast bioreactor for microbial protein production could be installed downstream of several carbon utilization technologies, including biological syngas fermentation or electrochemical CO_2_ conversion systems.

This study aims to investigate biological ethanol production *via* gas fermentation by *C. ljungdahlii Δaor1* from pure CO, supplemented with up to 200 mM acetate to simulate a two-stage system in a single bioreactor (Stage A). The Δ*aor1* mutant harbors a deletion of the gene encoding aldehyde:ferredoxin oxidoreductase 1 (AOR1) and was previously shown to produce higher ethanol titers than wild-type *C. ljungdahlii* [15]. AOR1 is one of two molybdenum-dependent isozymes that catalyze the first of two reactions in the acetate-to-ethanol pathway. Although its regulatory role is not fully understood, AOR1 seems to favor the reverse reaction of ethanol oxidation to acetate [15]; thus, *Δaor1* deletion redirects flux towards higher ethanol in the presence of pure CO. However, acetate also remains in the effluent of the first-stage bioreactor. In a second step, the ethanol-rich effluent containing remaining acetate from the CO gas fermentation was coupled to an aerobically operated yeast fermentation bioreactor to produce microbial protein by the baker’s yeast *S. cerevisiae* (Stage B).

## 2. Methods

### 2.1. Microbial strain and medium composition

Wild-type *Clostridium ljungdahlii* PETC (DSM 13528) was obtained from the German Collection of Microorganisms and Cell Cultures GmbH (DSMZ). Deletion of *aor1* was constructed according to [15]. 100 mL pre-cultures were grown in a PETC medium containing 5 g L^−1^ fructose and incubated overnight to the mid-exponential growth (OD_600_ ∼ 0.5–0.9), as described previously [16]. Wild-type *Saccharomyces cerevisiae* S288C (ATCC 204508) was obtained from ATCC (Manassas, VA, USA). Pre-cultures of *S. cerevisiae* were grown in baffled flasks containing 50 mL of yeast peptone dextrose (YPD) medium at 30°C and 200 rpm overnight, as described previously [1]. Flask cultivations of *S. cerevisiae* were carried out in 500-mL baffled flasks containing 50 mL of yeast nitrogen base (YNB) medium. The YNB medium consisted of (NH_4_)_2_SO_4_ (5 g L^−1^), KH_2_PO_4_ (1 g L^−1^), MgSO_4_·7H_2_O (1.025 g L^−1^), NaCl (0.1 g L^−1^), CaCl_2_ (0.132 g L^−1^), 10 mL trace elements solution (100×) (see Supplementary Data), and 10 mL vitamin solution (100×) (see Supplementary Data). MES (19.5 g L^−1^) was added as a buffering agent, and acetate (200 mM), ethanol (200 mM), or ethanol-acetate mixture (200mM + 200 mM) was supplied as the carbon source. The medium pH was adjusted to 5.5 prior to inoculation. Flasks were inoculated with a pre-culture grown in YPD medium to an initial OD_600_ of 0.05. Cultivations were conducted at 30°C and 100 rpm for 96 h. Samples were collected every day at 2-h intervals to monitor OD_600_, pH, and acetate and ethanol concentrations.

### 2.2. Setup and operating conditions of the ethanol bioreactor

*C. ljungdahlii* was grown anaerobically at 37°C in PETC medium using a continuous stirred-tank reactor with a working volume of 2.0 L (Sartorius Stedim Biostat® B-DCU system, Göttingen, Germany). The bioreactor was inoculated with a 100 mL pre-culture, and an initial sample was taken at time point zero, directly after inoculation. The fermentation was maintained in batch mode with yeast extract at 1 g L^−1^ and a pH of 6.0 until the OD_600_ reached ∼0.5, after which the bioreactor was switched to continuous operation mode. The yeast extract was gradually removed from the influent media over the initial two-week period, and the pH was gradually reduced to 5.5. The pH was kept constant with HCl and KOH in response to real-time pH measurements. The bioreactor was continuously supplied with pure CO at a gas flow rate of 75 mL min^-1^. In continuous operation, a medium feed was set to a hydraulic retention time (HRT) of 0.7 days, corresponding to a dilution rate of 0.06 h^-1^. The bioreactor volume was monitored by weight.

### 2.3. Setup and operating conditions of the yeast bioreactor

Cultivation of *S. cerevisiae* was performed in a 2-L bioreactor (MyFerm, Landgraf Laborsysteme HLL GmbH, Langenhagen, Germany). The cell-containing effluent from the *C. ljungdahlii* fermentation was filtered through a hollow-fiber cell recycling module (Minikros 20 cm 0.2 μm PES 1 mm 1.5TC X 3/4TC, Repligen, Breda, The Netherlands), and the bioreactor was filled to a working volume of 1,500 mL with cell-free effluent. Prior to feeding to Stage B, ethanol and acetate concentrations were measured again in the collection bottles. These concentrations were used to calculate the ethanol-to-acetate molar ratios and substrate consumption rates (**Table 1**).

**Table 1.** Biomass formation and substrate consumption in Stage B.

| Bottle from collection period | **1** | **2** | **3** | **4** | **5** | **6** | **7** | **8** |
|---|---|---|---|---|---|---|---|---|
| Ethanol: acetate molar ratio measured prior to Stage B feeding | 4.1: 1 | 1.4: 1 | 2.0: 1 | 1.6: 1 | 1.9: 1 | 2.9: 1 | 2.1: 1 | 1.9: 1 |
| Biomass production rate [g l<sup>-1</sup> h<sup>-1</sup>] | 0.006 ± 0.020 | 0.029 ± 0.010 | 0.043 ± 0.004 | 0.012 ± 0.000 | 0.023 ± 0.015 | 0.119 ± 0.044 | 0.213 ± 0.032 | 0.048 ± 0.039 |
| Acetate consumption rate [g l<sup>-1</sup> h<sup>-1</sup>] | 0.012 ± 0.000 | 0.038 ± 0.009 | 0.050 ± 0.003 | 0.022 ± 0.000 | 0.026 ± 0.010 | 0.088 ± 0.042 | 0.182 ± 0.035 | 0.078 ± 0.036 |
| Ethanol consumption rate [g l<sup>-1</sup> h<sup>-1</sup>] | 0.026 ± 0.019 | 0.045 ± 0.019 | 0.072 ± 0.003 | 0.011 ± 0.000 | 0.040 ± 0.021 | 0.174 ± 0.055 | 0.287 ± 0.042 | 0.123 ± 0.047 |
| Yield [g<sub>biomass</sub> g<sub>ethanol + acetate</sub><sup>-1</sup>] | 0.21 ± 0.18 | 0.35 ± 0.04 | 0.35 ± 0.03 | 0.37 ± 0.00 | 0.31 ± 0.11 | 0.45 ± 0.05 | 0.45 ± 0.01 | 0.22 ± 0.14 |

The bioreactor was continuously flushed with sterile compressed air at a gas flow rate of 200 mL min^-1^. The system was inoculated with an *S. cerevisiae* pre-culture to a starting OD_600_ of 0.05. The bioreactor was operated at 30°C, pH 5.5, and a stirring speed of ∼1,000 rpm (Stuart US151 Magnetic Stirrer, Cole-Parmer, Vernon Hills, IL, USA) for 1,600 h. The pH was regulated at 5.5 by adding HCl (3 M). Following inoculation, the bioreactor was operated in batch mode for 4 days to establish microbial growth before shifting to continuous mode. The bioreactor was fed with sterile filtered effluent from the collection bottles (Stage A) at flow rates ranging from 0.1 mL min^-1^ to 2.0 mL min^-1^, corresponding to dilution rates of 0.004 h^-1^ and 0.08 h^-1^, respectively. A YNB bypass medium (composition in Supplementary Data) with 10 μL L^-1^ of antifoam 204 (Sigma-Aldrich Chemie GmbH, Taufkirchen, Germany) was added as an additional vitamin source after 41 days (∼1,000 h) of operation. The effluent-to-medium ratio was 60:40 (v/v).

### 2.4. Sample analyses

Samples were taken daily during the experimental period to determine growth, pH, product concentrations, and protein levels. When sampling, 2 mL of cell suspension was discarded first before a 10 mL sample was taken. Biomass concentration was measured by optical density at 600 nm using a BioMate™ 160 UV-Vis spectrophotometer (Thermo Fisher Scientific, Waltham, MA, USA). Samples were diluted with 100 mM phosphate-buffered saline (PBS) at pH 7.4 when OD_600_ values exceeded 0.5. Correlation factors from Schmitz et al. (2024) were used to convert optical density values into cell dry weight (CDW). Daily microscopy (Olympus BX41, Olympus, Tokyo, Japan) was conducted to ascertain the absence of contamination. The pH was assessed with an external pH probe (VWR pHenomenal® pH 1100L, Radnor, PA, USA). The concentrations of ethanol and acetate were analyzed using a high-performance liquid chromatography (HPLC) system (LC20, Shimadzu, Japan), which was equipped with an Aminex HPX-87H column and operated with 5 mM sulfuric acid as a liquid phase. The flow rate was set at 0.6 mL min^-1^, and the oven temperature was maintained at 65°C. The CO and CO_2_ compositions of the off-gas from the Stage A bioreactor were measured by mass spectrometry (PrimaBT, Thermo Fisher Scientific, Waltham, Massachusetts, USA). The volumetric CO consumption and CO_2_ production rates were calculated from the CO and CO_2_ mole fractions and the total molar off-gas flow rate, normalized to the bioreactor working volume. The volumetric CO feed rate was converted to a molar flow rate using the ideal gas law, assuming a temperature of 37°C and atmospheric pressure (1 atm). CO conversion efficiency was calculated as the ratio of the molar CO consumption rate to the molar CO feed rate, expressed as a percentage. For the Stage B bioreactor, CO_2_ production rates were estimated from a carbon balance by subtracting the carbon incorporated into yeast biomass from the carbon consumed as ethanol and acetate. A carbon mass fraction of 0.5 g_C_ g_CDW_^−1^ was assumed for yeast biomass. CO_2_ production was not measured directly. Protein concentrations in the yeast bioreactor were measured using the Lowry method [17]. For this, 2 mL samples were taken. The samples were centrifuged at 13,000 rpm, washed with 1 mL of ddH_2_O, and dissolved in 1 mL of NaOH (1 M). The samples were stored at -20°C until the protein measurement.

## 3. Results

### 3.1. CO can be efficiently converted to ethanol using acetate supplementation

Acetogens, such as *C. ljungdahlii*, produce ethanol and acetate depending on their thermodynamic and energetic constraints. In the oxidation of CO to CO_2_, reduced ferredoxin (Fd_red_) is generated, leading to an excess of low-redox-potential reducing equivalents when CO is used as the sole electron source. Fd_red_ can be used as a reductant by the aldehyde:ferredoxin oxidoreductase (AOR), which converts acetic acid to acetaldehyde. Acetaldehyde is further reduced to ethanol by an alcohol dehydrogenase. A recent publication showed that using CO as the sole feedstock and augmenting the fermentation with acetate shifted the metabolism toward the more reduced fermentation product, ethanol [11]. Furthermore, deleting the gene encoding the AOR1 isozyme further shifted product formation towards ethanol, resulting in the highest ethanol-to-acetate ratio [15]. To achieve high ethanol concentrations for microbial protein production in a second fermentation (Stage B), *C. ljungdahlii Δaor1* was grown in a chemostat using pure CO as the carbon and electron source. After an initial batch phase with pure CO in the absence of acetate supplementation, continuous cultivation was started, and a constant feed of 30 mM acetate was added to the bioreactor. Once the bioreactor reached steady state after 1400 h (**Figure S1**), the run time was set to 0 h (**Figure 1)**. At 47 h, the acetate supplement was increased to 50 mM, then to 100 mM at 169 h, 150 mM at 789 h, and 200 mM at 1008 h. The effluent was collected in a collection bottle at different time frames, designated as Collection periods 1-8 (**Figure 1**). The effluent collected from these bottles, which contained variable mixtures of ethanol and acetate, was used directly as a growth medium for the yeast *S. cerevisiae* during the second fermentation stage.

**Figure 1.**
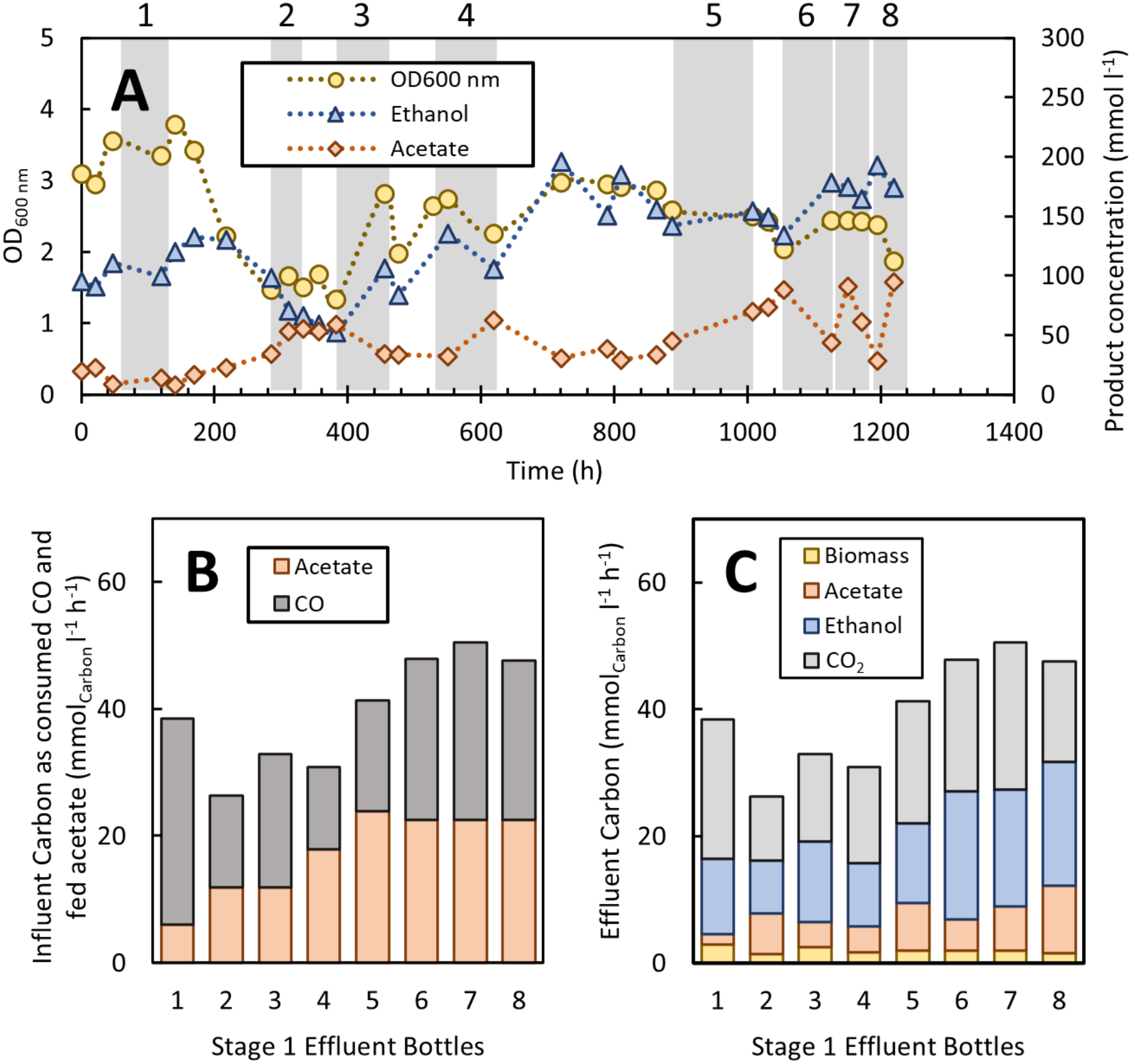
CO to ethanol and acetate conversion by *C. ljungdahlii Δaor1*. **(A)** CSTR data plotting OD_600 nm_ (yellow circles), absolute ethanol concentrations (blue triangles), and acetate concentrations (orange diamonds). Collection periods are indicated in grey. **(B)** Total CO consumed and acetate fed across the collection periods. **(C)** Carbon composition of the effluent across the collection periods. Acetate supplementation: 50 mM at 47 h, 100 mM at 169 h, 150 mM at 789 h, 200 mM at 1008 h.

The chemostat fermentation of *C. ljungdahlii* with CO as the carbon and energy source yielded stable growth and ethanol and acetate production rates after 700 h of cultivation (**Figure 1A**). The highest ethanol concentrations were achieved by supplementing 200 mM acetate during Collection periods 6, 7, and 8, supporting the theory that electrons gained from CO oxidation are used to reduce extracellular acetic acid to acetaldehyde and, subsequently, to ethanol [12]. With a stepwise increase of acetate, an increased consumption of CO from 16.1 ± 4.3 mmol_carbon_ L^-1^ h^-1^ (carbon conversion of 18%) during Collection periods 2-4 compared to 26.1 ± 1.6 mmol_carbon_ L^-1^ h^-1^ (carbon conversion of 29%) during Collection periods 6-8 was observed (**Figure 1B**). Furthermore, more ethanol was produced with an increased acetate availability, reaching an 88% higher ethanol production rate of 19.4 ± 0.8 mmol_carbon_ L^-1^ h^-1^ or 0.45 ± 0.02 g L^-1^ h^-1^ during the Collection periods 6-8 compared to the Collection periods 2-4 (average production rate of 10.3 ± 2.1 mmol_carbon_ L^-1^ h^-1^ or 0.24 ± 0.05 g L^-1^ h^-1^) (**Figure 1C**). A 17.5 ± 4.5 mmol_carbon_ L^-1^ h^-1^ CO_2_ production rate as carbon loss was observed, which corresponds to 44.5 ± 7.2% of the total carbon input from consumed CO and supplemented acetate across the eight collection periods (**Figure 1C, Table S2**). A large proportion of the consumed CO was oxidized to CO_2_, producing a large pool of Fd_red_ in the process. The supplemented acetate likely alleviated the redox imbalance caused by using pure CO as a carbon and energy source. The CO_2_ formed could not be further used by *C. ljungdahlii* because no other reductant (*i*.*e*., H_2_) was added to the gas feed.

### 3.2. Ethanol supports higher yeast growth rates and biomass yields than acetate

Both ethanol and acetate can be environmentally sustainable substrate sources because they can be produced from renewable resources such as syngas. Compared to glucose, they are rapidly converted by microbes to acetyl-CoA with 100% carbon retention. However, CO_2_ is still formed downstream in metabolism for energy generation and biomass synthesis, meaning not all CO-derived carbon is bound in biomass, and CO_2_ is formed as a metabolic byproduct, which can be alleviated by adding H_2_.

Initial flask experiments with *S. cerevisiae* in minimal YNB medium (pH 5.5), which was supplemented with varying ethanol and acetate concentrations (60 mM to 600 mM), showed that ethanol-supported growth was possible at 600 mM (data not shown). In comparison, 300 mM acetate, when present at the start of cultivation, inhibited yeast growth. Based on these results, we decided to add a maximum of 200 mM of ethanol, acetate, or a mixture of ethanol and acetate in a subsequent flask experiment to estimate the growth rate µ and the biomass yield for the different substrates (**Figure 2**). We added a mixture of the two substrates because biological ethanol production processes *via* syngas fermentation or electrochemical CO_2_/CO reduction yield both products.

**Figure 2.**
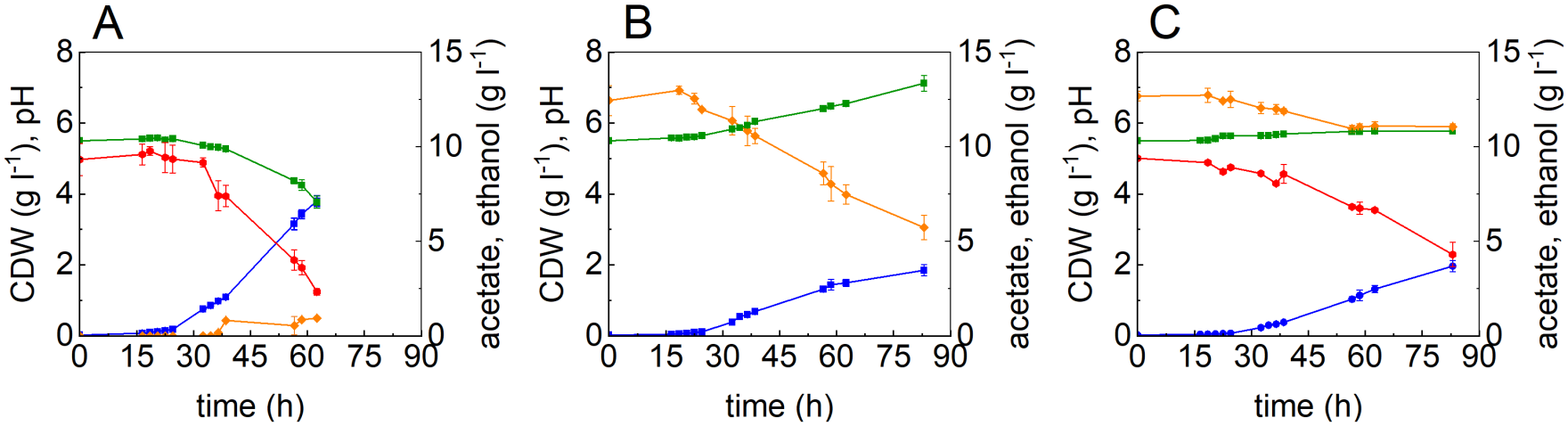
Flask experiment data of *S. cerevisiae* grown on different substrates. **(A)** Ethanol (200 mM). **(B)** acetate (200 mM). **(C)** acetate (200 mM) + ethanol (200 mM). Biomass in g L^-1^ (blue), pH (green), ethanol in g L^-1^ (red), and acetate in g L^-1^ (orange). Values represent the mean of three replicates (n = 3).

The flask experiment results showed that pure ethanol is the preferred substrate for *S. cerevisiae*, as indicated by growth rate and biomass yield. Compared to acetate as a substrate, the biomass yield on ethanol (Y_x/EtOH_) was 0.54 g g^-1^ and approximately double the yield (**Figure 2A**) compared to acetate (Y_x/AcOH_ = 0.29 g g^-1^) (**Figure 2B**). This was expected because ethanol is more reduced than acetate and its oxidation during assimilation generated NADH that can be used for ATP production. The observed values are consistent with values reported in the literature [18,19]. We also observed faster growth on ethanol (µ_EtOH_=0.17 h^-1^) than on acetate (µ_AcOH_=0.09 h^-1^). Adding a mixture of 200 mM acetate and 200 mM ethanol as substrates to the yeast resulted in a comparable growth rate (µ_AcOH/EtOH_=0.11 h^-1^) (**Figure 2C**) and yield (Y_x/AcOH_EtOH_= 0.29 g g^-1^) compared to the pure acetate condition. However, we observed incomplete substrate consumption, likely due to the high initial total substrate concentration, which caused growth inhibition at the start of cultivation. Yet, ethanol was preferentially metabolized by the yeast, as indicated by a faster decrease in ethanol concentration than in acetate, suggesting that ethanol is primarily used for rapid energy generation.

Maintaining stable pH levels is a challenge when using acetate as a substrate. As observed previously, around 0.9 g L^-1^ h^-1^ of KOH was required to maintain the pH at 6.4 in the Stage A bioreactor and 0.56 g L^-1^ h^-1^ of HCl in the Stage B yeast bioreactor [1], making acid/base consumption one of the most costly utilities in the bioprocess [20]. From the flask experiments, we observed an increase in pH as acetate was depleted, due to the low buffering capacity of MES and the lack of active pH control (**Figure 2B**). Under ethanol cultivation conditions, we observed a drop in pH (**Figure 2A**). Excess ethanol was either incompletely oxidized to acetate or completely oxidized to CO_2,_ thereby acidifying the solution. The mechanism of acetate accumulation in the bulk medium might be explained by ethanol conversion exceeding the capacity of the TCA cycle [4]. In addition, acetate might have accumulated under high ethanol flux conditions because the yeast can generate energy more rapidly from incomplete ethanol oxidation. The two-step oxidation of ethanol to acetate directly generates two molecules of NADH, whereas the complete oxidation of acetate via the TCA cycle requires a longer sequence of reactions to generate reducing equivalents.

In contrast to flask experiments with a sole carbon source, ethanol or acetate, a stable pH of around 5.5 was observed in the ethanol-acetate co-feeding condition (**Figure 2C**), attributed to a balance between acidification from CO_2_ and acetic acid release and alkalinization driven by proton uptake during acetate assimilation. Ethanol-acetate co-feeding was, therefore, the preferred condition for pH control, and this was the reason we did not optimize the solventogenic bioreactor to produce only ethanol without acetate.

Subsequently, *S. cerevisiae* was grown continuously in a stirred-tank bioreactor, which was fed with effluent from different collection periods of the *C. ljungdahlii Δaor1* fermentation. At the beginning of continuous cultivation, only nutrients from the *C. ljungdahlii Δaor1* fermentation were added, using an ethanol-acetate mixture as the substrate. A biomass concentration of 2.5 g L^-1^ was reached (**Figure 3A**). However, the dilution rate was limited to 0.02 h^-1^, and substrate consumption was incomplete, resulting in a maximum biomass production rate of 0.043 g_CDW_ L^-1^ h^-1^ (**Figure 3Bc**). At dilution rates beyond 0.02 h^-1^, a washout was observed, indicating micronutrient limitation. After 1000 h of cultivation, we added an additional micronutrient feed (YNB medium) to the feed from the collection bottles of the *C. ljungdahlii Δaor1* fermentation.

**Figure 3.**
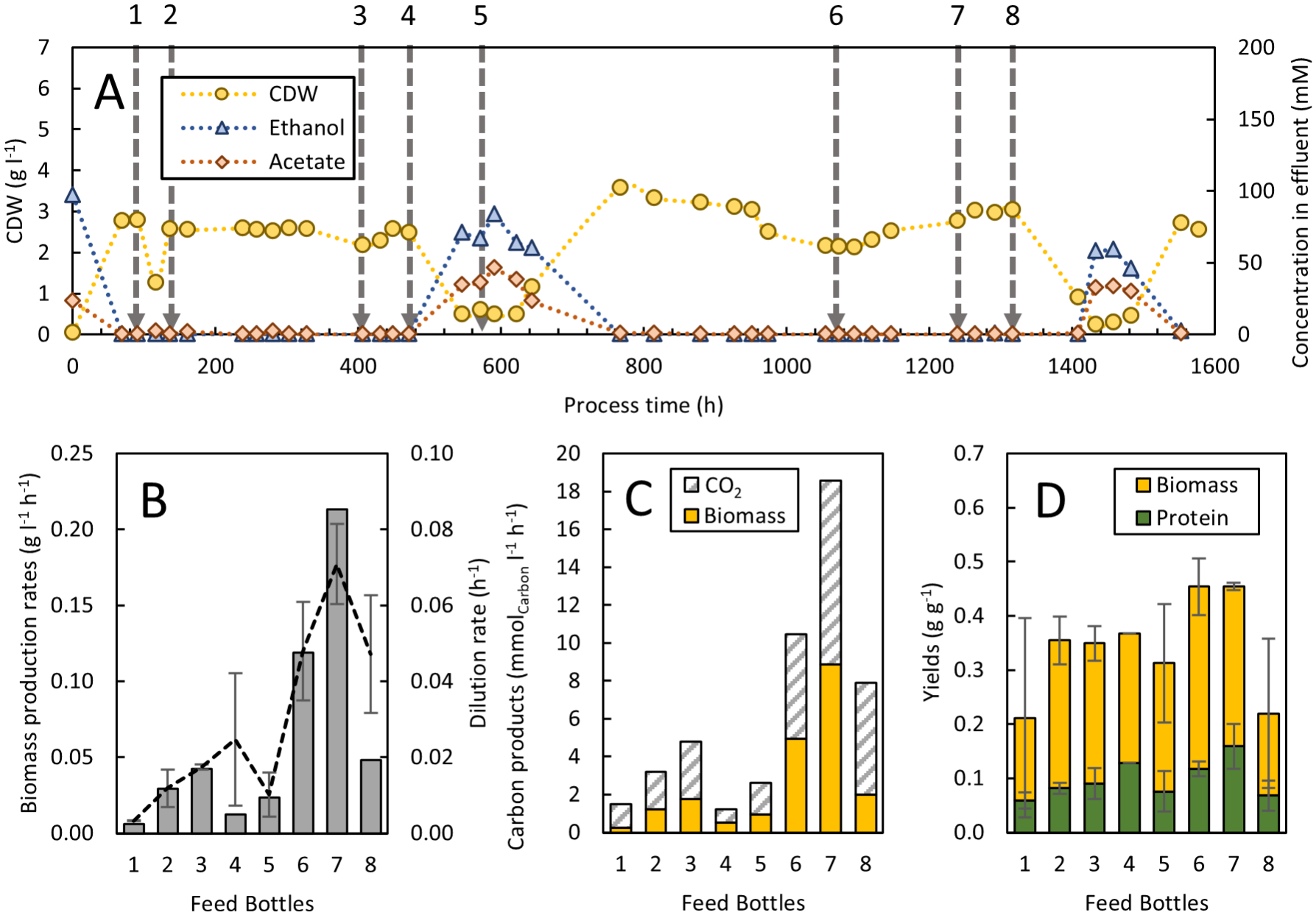
Ethanol and acetate carbon conversion to *S. cerevisiae* biomass. **(A)** CSTR data plotting biomass in g_CDW_ l^-1^ (yellow circles), absolute ethanol (blue triangles), and acetate (orange diamonds) concentrations. The installations of each collection period are indicated with grey lines. **(B)** Biomass production rates from substrates in different collection periods (grey bars) and dilution rate (dashed line). **(C)** Converted carbon products of the effluent from each collection period, shown as stacked bars representing carbon incorporated into yeast biomass and carbon released as CO_2_. **(D)** *S. cerevisiae* biomass and protein yields.

After this change in the feeding medium, 100% ethanol and acetate consumption at a dilution rate of 0.07 h^-1^ was reached (**Figure 3B**, for the substrate in Collection period 7). The maximum biomass production rate was 0.21 g_CDW_ L^-1^ h^-1^ (**Figure 3B**, for the substrate in Collection period 7, **Table 1**). An HCl addition rate of 0.02 g L^-1^ h^-1^ was required for the substrate from Collection bottles 6 and 7 to maintain a stable pH of 5.5 in the bioreactor after complete consumption of ethanol and acetate. Compared with the previously published Power-to-Vitamin system, in which acetate was the sole carbon and energy source, the HCl consumption to maintain a pH of 5.5 was 0.56 g L^-1^ h^-1^ [1]. Thus, acid consumption was 28 times lower when an ethanol-acetate mixture was used as the substrate. The biomass yield from the ethanol-acetate mixture in Collection periods 6 and 7 was 0.45 g g^-1^ (**Figure 3D, Table 1**). The yield is 60% higher than the observed biomass yield on pure acetate (0.28 g g^-1^) [1], which is consistent with literature values [18]. The protein mass fraction determined by the Lowry method ranged from approximately 25-35% of CDW (**Figure 3D**), which is lower compared to previously reported values when acetate was used as a carbon source. Notably, we achieved the highest protein mass fraction, 35% and 0.075 g_protein_ L^−1^ h^−1^, when biomass production rates were maximal (for the substrate in Collection period 7), likely due to suboptimal cultivation conditions. Such variations in protein content are influenced by several factors, including the choice of carbon source, the carbon-to-nitrogen ratio, and the trace element composition [21].

## 4. Discussion

The results demonstrate that an ethanol-acetate mixture produced *via* CO gas fermentation is a suitable carbon source for subsequent aerobic yeast cultivation. Increasing acetate supplementation in Stage A coincided with higher ethanol production rates, reaching 19.4 ± 0.8 mmol_carbon_ L^−1^ h^−1^ (0.45 ± 0.02 g L^-1^ h^-1^) during Collection periods 6–8, as well as an increased CO uptake. This response is consistent with earlier studies that suggest acetate availability may serve as an additional sink for reducing equivalents generated during CO oxidation (Schulz et al., 2023; Kwon et al., 2022). In particular, Oh et al. demonstrated that reductive acetate uptake in *Eubacterium callanderi* KIST612 facilitates NADH oxidation, thereby enhancing CO consumption and metabolic activity [22]. However, the present experiments do not quantify intracellular electron fluxes, and no direct evidence of pathway activity is given. Compared to Schulz et al., who reported a maximum ethanol production rate of 0.23 ± 0.01 g L^−1^ h^−1^ with the addition of 15 mM acetate [11], the ethanol production rate was doubled with the addition of 200 mM acetate in this study. The maximum average ethanol-acetate ratio during Collection periods 6-8 was 2.3 ± 0.5, which was relatively low compared to earlier observations and an ethanol-acetate ratio of 92.96 ± 28.39 [11]. This was likely due to an incomplete conversion of the fed acetate into ethanol.

The increased ethanol production was accompanied by a loss of carbon as CO_2_ in Stage A. Across the eight collection periods, the reported CO_2_ production rate averaged 17.5 ± 4.5 mmol carbon L^−1^ h^−1^, equivalent to 44.5 ± 7.2% of the combined carbon input from consumed CO and supplemented acetate. Thus, although acetate supplementation improved ethanol production, a substantial fraction of the carbon entering the process was not retained in the liquid products. This illustrates an important trade-off between providing reducing power through CO oxidation and maximizing carbon retention, requiring further process optimization. However, supplementing H_2_ could have recovered this CO_2_ in Stage A.

The flask experiments provided a basis for selecting a substrate for Stage B. When cultivating yeast on ethanol alone, a higher specific growth rate and biomass yield (0.17 h^−1^ and 0.54 g g^−1^, respectively) were achieved compared to yeast grown on acetate (0.09 h^−1^ and 0.29 g g^−1^). These findings may be partly explained by the additional reducing equivalents generated during the oxidation of ethanol to acetate, which can contribute to cellular energy metabolism and biosynthetic reactions [23]. However, yeast supplied with both substrates, ethanol and acetate, showed a lower yield (0.29 g g^−1^) compared to ethanol alone, and substrate consumption was incomplete. The flask results support the feasibility of simultaneous substrate utilization, but no clear advantage of mixed substrates in biomass yield was evident. A clear advantage of mixed-substrate cultivation, however, was the reduced requirement for pH adjustment. Acetate assimilation tends to increase the culture pH, whereas ethanol oxidation and the associated formation of acidic products result in medium acidification. The simultaneous utilization of ethanol and acetate resulted in a comparatively stable pH observed in the mixed-substrate flask experiment and a low base/acid demand during continuous cultivation.

In continuous Stage B operation, the best performance was observed after the introduction of an additional nutrient feed. During feeding from the bottle in Collection period 7, the biomass production rate reached 0.21 g_CDW_ L^−1^ h^−1^, while the biomass yield was approximately 0.45 g g^−1^ of consumed ethanol plus acetate. This is about 1.6-fold higher than the previously reported yield of 0.28 g g^−1^ on acetate alone [1]. The comparison suggests that ethanol in the feed improves biomass yield, although nutrient availability also plays a considerable role in running the bioreactor at high dilution rates. In the yeast bioreactor, an HCl addition rate of 0.02 g L^−1^ h^−1^ was observed for the substrate from Collection periods 6 and 7, compared with a previously reported HCl addition rate of 0.56 g L^−1^ h^−1^ for acetate-only cultivation [1]. Even though some of the HCl requirement in Stage B is coming from the higher pH of the incoming Stage A effluent (6.4 in [1] compared to 5.5 in this system), a markedly lower amount of pH-control reagent is required in Stage B with an ethanol-acetate mixture.

Protein formation is a further consideration when evaluating the process as a microbial-protein production platform. The protein mass fraction measured by the Lowry assay was approximately 25–35% of cell dry weight, with the highest value observed during the period of highest biomass productivity. This value is lower than the approximately 40% previously reported for acetate-only cultivation [1]. Thus, maximizing biomass productivity does not necessarily maximize protein yield. However, this difference in protein yields cannot be directly attributed to the use of an ethanol-acetate mixture as a substrate. Sakarika et al. demonstrated that microbial protein content varies with substrate and growth conditions [24], while Vieira-Lara et al. showed that ethanol-grown yeasts can achieve high protein fractions, with biomass composition depending on the physiological growth conditions [25]. Thus, the choice of the substrate, as well as cultivation conditions, including nutrient availability and carbon-to-nitrogen balance, may have contributed to the lower protein fraction observed in the present study. Future studies should investigate the effects of nutrient supplementation and cultivation conditions on biomass composition and evaluate protein productivity alongside biomass productivity to optimize overall process performance.

## 5. Conclusions

Ethanol can be a promising substrate for microbial protein production because it yields high biomass and offers advantages such as low base consumption for pH regulation. This study demonstrated microbial protein production with *S. cerevisiae*, coupling the protein production system (Stage B) to ethanol production from gas fermentation of CO (Stage A). The fermentation with *C. ljungdahlii Δaor1* achieved the highest CO consumption and ethanol concentrations when supplemented with 200 mM acetate during Collection periods 6–8. This supports the idea that electrons from CO oxidation facilitate the reduction of acetate to ethanol, and the process is tunable to generate different ethanol-acetate mixtures. In Stage B, the suitability of a mixed substrate was demonstrated by complete consumption of ethanol and acetate and a maximum biomass production rate of 0.21 g_CDW_ L^−1^ h^−1^. Compared with acetate as a sole substrate, the ethanol-acetate mixture resulted in lower acid and base consumption and a 60% higher biomass yield of 0.45 g g^-1^. Lower pH control reduces the chemical consumption and salt accumulation in continuous cultivation. However, techno-economic and life-cycle assessments are required to determine whether the reduced consumption of pH-control reagents translates into overall economic and environmental benefits. In general, emerging CO and CO_2_ conversion technologies, such as syngas fermentation and electrochemical CO2 conversion, often produce mixtures of different carbon-containing compounds rather than a single product. Therefore, the use of flexible substrates for microbial protein production can become increasingly important. The usage of an ethanol-acetate mixture reported in this study highlights the potential of a two-stage approach for integrating different upstream carbon-conversion technologies.

## Acknowledgements

The authors acknowledge support from the Alexander von Humboldt Foundation in the framework of the Alexander von Humboldt Professorship that is endowed by the Federal Ministry of Education and Research in Germany, the CO_2_ Research Center (CORC) funded by the Novo Nordisk Foundation with grant number NNF21SA0072700, and the 2023 Leibniz Prize that is given by the German Research Foundation (DFG) (all to L. T. A.). The authors gratefully acknowledge financial support from the Novo Nordisk Foundation within the Acetate Consortium project (grant agreement number NNF23SA0083722). Finally, thanks to the DFG and Baden-Württemberg through the Großgeräte der Länder Program to LTA (445484440).

## Data Availability

The data underlying this article will be shared on reasonable request to the corresponding author.

## CRediT authorship contribution statement

Lisa Marie Schmitz: Writing – review & editing, Writing – original draft, Methodology, Investigation, Data curation, Conceptualization, Supervision, Project administration. Joshua B. M^c^Cluskey: Writing – review & editing, Writing – original draft, Methodology, Investigation, Conceptualization, Data curation. Saskia T. Baur: Writing – review & editing, Investigation, Supervision, Project administration. Alfred M. Spormann: Writing – review & editing, Conceptualization. Largus T. Angenent: Writing – review & editing, Supervision, Project administration, Funding acquisition, Conceptualization.

