## Supplementary Data for "Producing an ethanol-acetate mixture in the syngas-fermenting first stage reduces the pH-control requirements in the yeast-producing second stage of a CO-to-Protein system"


#### The joint production of ethanol and acetate in CO electroreduction

Across recent studies of electrochemical CO reduction to multicarbon liquids, the molar acetate-to-ethanol production ratio varies by more than an order of magnitude, from 0.17:1 to 2.2:1, depending on catalyst composition and on the engineered cathode microenvironment (Table S1). The breadth of the acetate-to-ethanol production ratio underscores that ethanol-versus-acetate selectivity in electrochemical CO reduction is governed jointly by catalyst surface chemistry and by the local pH and cation environment imposed by the membrane and electrolyte.

**Table S1**. Ethanol and acetate Faradaic efficiencies and molar production ratios across the catalyst/system designs.

| # | First author | Catalyst | Ethanol FE | Acetate FE | AcO:EtOH (mol, EtOH=1) | Publication status |
| --- | --- | --- | --- | --- | --- | --- |
| 0 | Baseline | CuO-derived Cu | 38% | 10% | 0.53 | |
| 1 | Yali Ji | $o\text{-}Cu/CeO_2$ | 70% | 6% | 0.17 | Under revision |
| 2 | Yong Wang | ZnSnAuBiCuO (focuses on n-PrOH) | 17% | 3% | 0.35 | [1] |
| 3 | Yali Ji | CuNi (focuses on n-PrOH) | 20% | 10% | 1.0 | Nature Energy, under revision |
| 4 | Qiu-Cheng Chen | Cu, f-BPMEA (CEL:AEL 0.5) | 43% | 47% | 2.2 | [2] |
| 5 | Wenjin Zhu | CuSn, FB-BPM | 30% | 20% | 1.3 | [3] |
| 6 | Rui Kai Miao | Cu + porous separator | 15% | 10% | 1.33 | [4] |
| 7 | Shuang Yang | CuO–C12 (focuses on n-PrOH) | 20% | 12% | 1.2 | Nature Catalysis, under revision |
| 8 | Ji-Yoon Song | Cu-3s | 24% | 7% | 0.58 | [5] |
| 9 | Rui Wang | CuAl LDH | 45% | 27% | 1.2 | Under revision |

**Medium composition**

Yeast nitrogenous base medium (YNB) consisted of $(NH_4)_2SO_4$ (5 g $L^{-1}$), $KH_2PO_4$ (1 g $L^{-1}$), $MgSO_4$ x $7H_2O$ (1.025 g $L^{-1}$), NaCl (0.1 g $L^{-1}$), $CaCl_2$ (0.132 g $L^{-1}$), 10 mL trace elements (100 x), 10 mL vitamins (100 x) (see growth medium composition). In the bioreactor, no MES buffer was added. The pH was adjusted to 5.5.

YNB trace element solution (100x): $H_3BO_3$ (50 mg $L^{-1}$), $CuSO_4$ x $5H_2O$ (6.25 mg $L^{-1}$), KI (10 mg $L^{-1}$), $FeCl_3$ x 6 $H_2O$ (33.33 mg $L^{-1}$), $MnSO_4$ (44.77 mg $L^{-1}$), $Na_2MoO_4$ x $2H_2O$ (23.51 mg $L^{-1}$), and $ZnSO_4$ x $7H_2O$ (71.3 mg $L^{-1}$)

YNB vitamin solution (100x): myo-inositol (200 mg $L^{-1}$), thiamine HCl (32 mg $L^{-1}$), pyridoxine HCl (40 mg $L^{-1}$), D-pantothenic acid hemicalcium salt (40 mg $L^{-1}$), biotin (0.2 mg $L^{-1}$), riboflavin (20 mg $L^{-1}$), aminobenzoic acid (20 mg $L^{-1}$), and nicotinic acid (40 mg $L^{-1}$)

### Supplementary Data

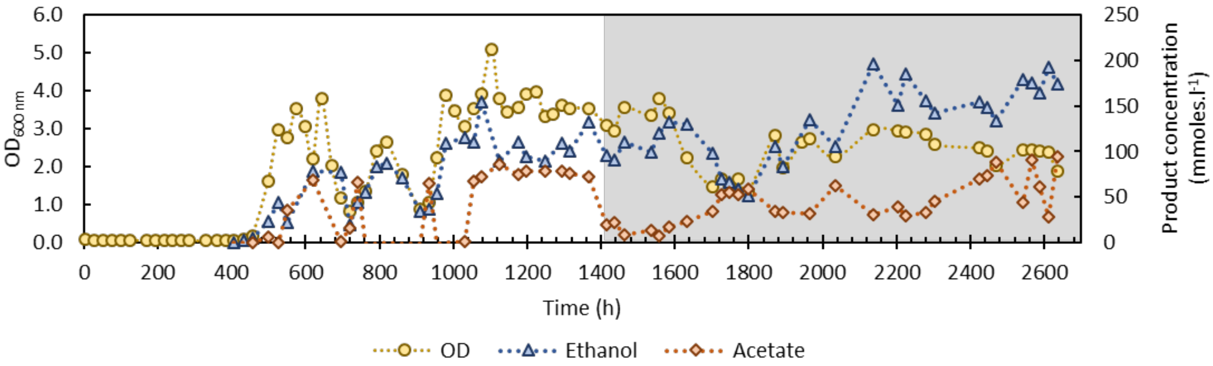


**Figure S1. Complete CSTR data plotting of CO to ethanol and acetate conversion by *C. ljungdahlii* Δ*aor1*.** $OD_{600\ nm}$ (yellow circles), absolute ethanol concentrations (blue triangles), and acetate concentrations (orange diamonds). The figure displays the complete dataset. Continuous cultivation with a constant feed of 30 mM acetate was started at 650 h. The period highlighted in grey corresponds to the time window at steady-state condition shown in Figure 1, where the time axis was reset to 0 h.

**Table S2.** Percentage of carbon going to ethanol, acetate, biomass, and $CO_2$.

| Bottle from Collection periods | 1 | 2 | 3 | 4 | 5 | 6 | 7 | 8 |
|---|---|---|---|---|---|---|---|---|
| In | | | | | | | | |
| Acetate supplemented [mM] | 50 | 100 | 100 | 150 | 200 | 200 | 200 | 200 |
| Acetate feed [$mmol_{Carbon}$ $l^{-1}$ $h^{-1}$] | 6.0 | 11.9 | 11.9 | 17.9 | 23.9 | 22.5 | 22.5 | 22.5 |
| CO consumed [$mmol_{Carbon}$ $l^{-1}$ $h^{-1}$] | 32.4 | 14.4 | 21.0 | 12.9 | 17.4 | 25.3 | 27.9 | 25.0 |
| Out | | | | | | | | |
| Acetate [$mmol_{Carbon}$ $l^{-1}$ $h^{-1}$] | 1.7 | 6.3 | 4.0 | 4.0 | 7.5 | 4.9 | 6.9 | 10.7 |
| Acetate [% of carbon in] | 4 | 24 | 12 | 13 | 18 | 10 | 14 | 22 |
| Ethanol [$mmol_{Carbon}$ $l^{-1}$ $h^{-1}$] | 11.8 | 8.4 | 12.6 | 10.0 | 12.6 | 20.1 | 18.5 | 19.6 |
| Ethanol [% of carbon in] | 31 | 32 | 38 | 32 | 30 | 42 | 37 | 41 |
| Biomass [$mmol_{Carbon}$ $l^{-1}$ $h^{-1}$] | 2.9 | 1.4 | 2.4 | 1.7 | 2.0 | 2.0 | 2.0 | 1.5 |
| Biomass [% of carbon in] | 8 | 5 | 7 | 6 | 5 | 4 | 4 | 3 |
| $CO_2$ [$mmol_{Carbon}$ $l^{-1}$ $h^{-1}$] | 22.0 | 10.2 | 13.8 | 15.1 | 19.3 | 20.9 | 23.1 | 15.8 |
| $CO_2$ [% of carbon in] | 57 | 39 | 42 | 49 | 47 | 44 | 46 | 33 |
